# Unveiling structurally diverse and dose-dependent human NSUN2 mRNA targets

**DOI:** 10.64898/2026.12.10.772702

**Authors:** Hea Jin Hong, Mingyi Zhu, Ran Yang, Jiwon Kim, Kyrillos S. Abdallah, Danni Jin, Shriya Krishna, Franziska Bleichert, Wendy V. Gilbert

## Abstract

RNA modifying enzymes are frequently overexpressed in cancer, disrupting gene expression and cellular homeostasis. The NOL1/NOP2/SUN (NSUN) family methyltransferase NSUN2 is a major 5-methylcytosine (m^5^C) writer that targets diverse RNA species, and its elevated expression is often associated with aggressive cancer progression. However, how elevated NSUN2 levels influence mRNA recognition and reshape the mRNA methylation landscape remains unknown. Here, we used purified enzyme and libraries of mRNA fragments to characterize thousands of mRNA methylation sites that are sensitive to physiological variation in NSUN2. We demonstrated that NSUN2 recognizes mRNA substrates by binding a short base-paired region downstream of the accessible target cytosine based on chemical probing, systematic substrate mutagenesis, and cryo-EM. Furthermore, higher NSUN2 level drove methylation of a broader spectrum of RNA secondary structures. Together, these findings provide mechanistic insight into diverse mRNA target recognition when NSUN2 is abundant.

**Highlights:**

- Surveyed dose-dependent methylation across 32,000+ human transcripts
- Over 4,000 NSUN2 targets are dose-sensitive, including novel oncogene mRNAs
- DMS structure modelling and mutagenesis show dose-dependent NSUN2 mRNA recognition
- First NSUN2-mRNA cryo-EM structure reveals distinct recognition from tRNAs

**GRAPHICAL ABSTRACT:** 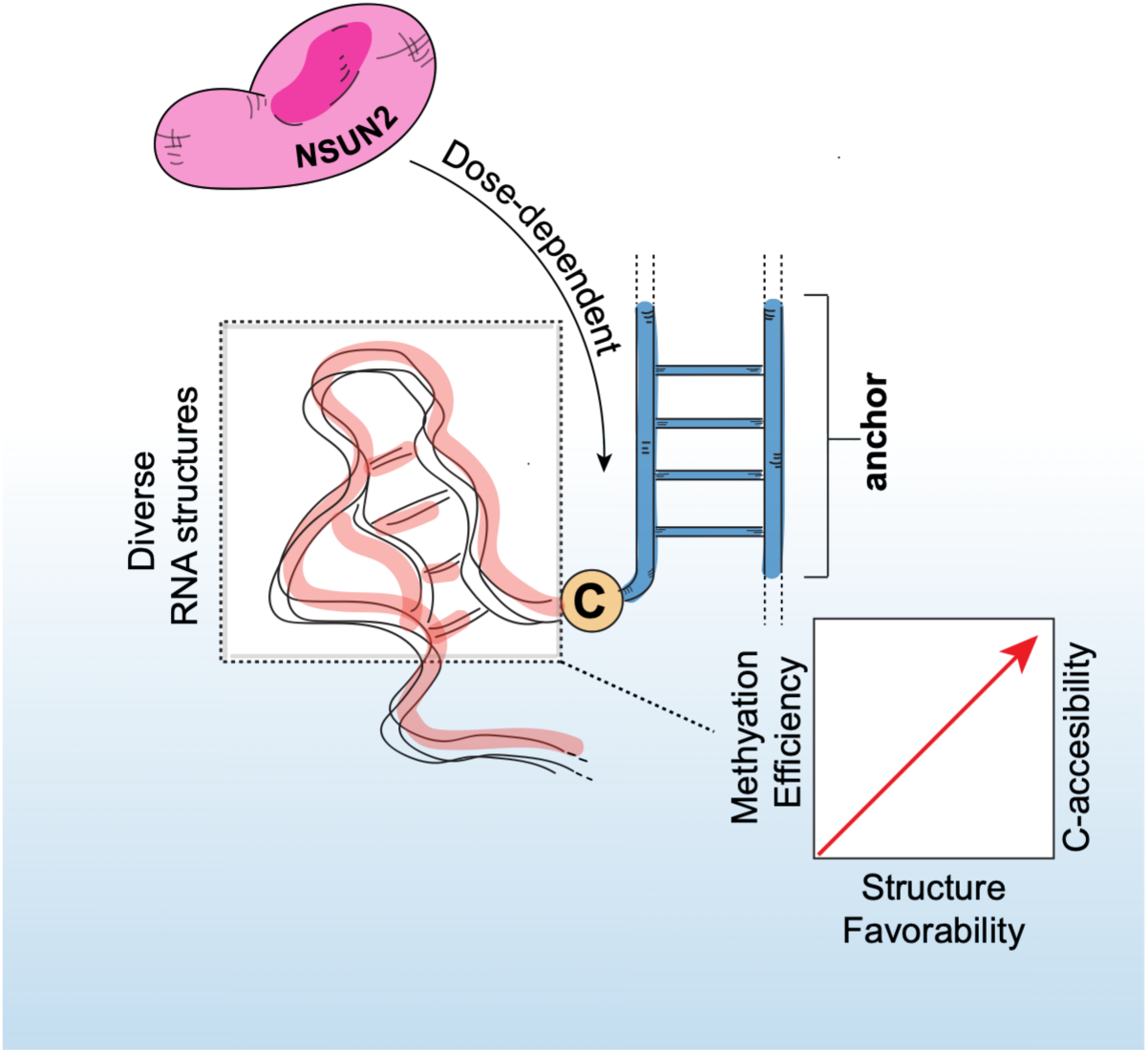

## INTRODUCTION

Human mRNAs are decorated with chemical modifications that modulate gene expression and govern cell fate. One of the major mRNA modifications is 5-methylcytosine (m^5^C), which has multifaceted functions in cells and participates in major steps of the mRNA life cycle, including mRNA splicing^1,2^, export^3^, translation^4^, and degradation^5^. m^5^C modification on mRNAs is mainly catalysed by NSUN2 methyltransferase, which is frequently overexpressed in various cancers and often associated with aggressive cancer phenotypes and tumorigenesis^5–8^. Patients with high NSUN2 levels tend to have a worse prognosis and lower survival^9^. Mechanistically, NSUN2 has been shown to methylate oncogene mRNAs, such as *HDGF, GRB2, PHGDH,* and *ATF4*, which are stabilized by m^5^C reader proteins including Y-box-binding protein 1 (YBX1)^6,10–15^, Aly/REF export factor (ALYREF)^3^, and lin-28 homolog B (LIN28B)^13^. Furthermore, m^5^C-mediated mRNA stabilization contributes to chemotherapy resistance^14^, radiotherapy resistance^15^, and multi-drug resistance^2^. Therefore, there is a pressing need to understand how increased level of NSUN2 impacts mRNA target recognition and reshapes cellular mRNA methylation pattern.

NSUN2 is broadly expressed in normal tissues where it modifies diverse RNA species including tRNAs, lncRNA, rRNA, and mRNAs. The challenge for understanding NSUN2’s oncogenic activity is to distinguish targets that are specifically affected by moderately elevated NSUN2 expression. mRNAs are likely to be dose-sensitive because known NSUN2 targets are sub-stoichiometrically methylated in human cells.^4,16^ Consistently, ∼ 2.5-fold elevation of NSUN2 transcripts in HeLa compared to HEK293T cells was associated with higher m^5^C occupancy in mRNAs.^17^ Identifying dose-sensitive m^5^C sites in mRNAs is hampered by the difficulty of precisely controlling NSUN2 expression in cells. A further challenge stems from the abundance of NSUN2 target sites in 5′ untranslated regions (5′ UTRs), which are underrepresented in poly(A)-selected mRNA sequencing libraries due to 3′ capture bias and RNA degradation during bisulfite treatment to reveal m^5^C sites.^18–24^ Alternative enrichment strategies that avoid this pitfall provide less quantitative readouts of m^5^C levels or lack single-nucleotide resolution.^16,24^ Thus, precise and comprehensive NSUN2-driven methylation patterns remain elusive.

One potentially promising approach would be to develop models to computationally predict dose-sensitive NSUN2 target sites based on knowledge of RNA features that promote or resist methylation. Recent cryo-EM structures of NSUN2 in complex with tRNA substrates suggest that NSUN2 primarily recognizes features of the tRNA fold, including a dual-stem architecture.^25–27^ While these structures provide important insight into NSUN2-RNA recognition, it remains unclear how NSUN2 engages mRNA substrates, which can present a broad range of structural contexts. In addition, it is not known how the expression level of NSUN2 differentially affects the methylation of specific mRNAs.

Here, we characterized dose-dependent mRNA methylation by NSUN2. We identified thousands of mRNA targets with increased m^5^C upon five-fold elevated NSUN2, which includes previously unidentified mRNAs of oncogenes. We investigated RNA sequence and structural features of efficient NSUN2 substrates by introducing a stable stem loop into an unstructured transcript. Single stem insertion was sufficient to promote methylation at C’s located one nucleotide upstream of the stem in mRNAs that were otherwise poor substrates. RNA structure predictions incorporating DMS probing data indicate that methylation efficiency is highly dependent on the location and accessibility of the target C; RNAs that infrequently sample favourable conformations were methylated only at higher concentrations of NSUN2. In endogenous mRNAs, NSUN2 preferentially modified substrates with a high base-pairing frequency downstream of the target C, similar to the synthetic stem loop context. However, we found that these stems are less stable than the synthetic stems and adopt dynamic structural conformations, allowing NSUN2 to target a wide variety of predicted RNA secondary structures in a dose-dependent manner. A cryo-EM structure of NSUN2 in complex with an mRNA substrate revealed similarities and differences compared to tRNA substrates that are consistent with greater flexibility in NSUN2-mediated mRNA site recognition. Overall, our results define a landscape of dose-responsive NSUN2 mRNA substrates and elucidate key molecular mechanisms underlying NSUN2–mRNA recognition.

## MATERIAL AND METHODS

### *In vitro* transcription of human 5’UTR pool and positive control sequence

The UTR pool^28,29^ and the positive control sequences (*SRRT, GRB2, RTN3, PWP2*)^4^ was PCR amplified using the 5’ T7 promoter sequence (GCTAATACGACTCACTATAAGG) and the reverse primer containing 3’ common (CACTCGGGCACCAAGGAC) handle with 4 different hexamer barcodes to distinguish the experimental conditions (unmethylated, methylated with low and high NSUN2) and the reverse primer binding site. The RT primer binding site consists of sequences without any G’s to avoid sequence changes during bisufite treatment. The PCR product was purified using DNA column cleanup kit (NEB) as indicated in the manufacturer’s protocol. The purified DNA template was supplied for the *in vitro* transcription reaction using Megashortscript T7 transcription kit (ThermoFisher AM1354) and the transcripts were co-transcriptionally capped with CleanCapAG (TriLink N-7113) for 2 h at 37 °C according to the manufacturer’s protocol. The transcripts were further purified using NEB RNA cleanup kit (T2030) per manufacturer’s protocol and stored in -80 °C for downstream assays.

### Expression and purification of full-length human NSUN2-WT and NSUN2-C271A

NSUN2 containing pET28(+) plasmid was obtained from Addgene deposited by Tanja Schirmeister (Addgene 188059). The plasmid was transformed into BL-21 Rosetta2 (DE3) pLysS cells and the cells were streaked on an LB with kanamycin (50 ug/mL) plate. A single colony was inoculated into 10 mL of Terrific broth (TB) with kanamycin (50 ug/mL) and was grown overnight. The overnight culture was then inoculated into 1 L of TB with kanamycin and grown till the OD of 0.5. The cells were induced with 500 *μ*M IPTG and the proteins were overexpressed overnight at 16 °C. The cells were resuspended in the lysis buffer (50 mM sodium phosphate pH 8.0, 300 mM NaCl, 10 mM imidazole, 0.1 % polysorbate-20) and lysed with 200 mg of lysozyme (L6876-10G) and benzonase (150 U; E1014-25KU). The lysate was then clarified by centrifugation for 1 h at 16,000 rpm. The supernatant was filtered using a 0.22 *μ*m filter and was loaded onto the pre-equilibrated (with lysis buffer) 5-mL Ni-NTA HiTrap column using FPLC. The bound protein was then washed with 5 column volume (CV) of lysis buffer. The protein was then eluted with a 10 CV gradient using the elution buffer (50 mM Sodium phosphate pH 8.0, 300 mM NaCl, 500 mM imidazole, 0.1 % polysorbate-20). The protein was eluted around 300 – 350 mM imidazole. The protein was then concentrated and loaded on Superdex 16/600 200 pg column, pre-equilibrated with the storage buffer (50 mM sodium phosphate, pH 8.0, 300 mM NaCl, 1 mM EDTA, 2 mM DTT, 0.1 % polysorbate-20). The protein was concentrated using Amicon Ultra 4 30K centrifugal filters and adjusted to 40 % glycerol. The protein was then stored at -20 °C.

To generate a mutant protein for slower release of the substrate, the cysteine at 271 position (UGC) was mutated to alanine (GCC) by PCR amplifying the plasmid using the overlapping primers at the target position. The mutant protein was expressed and purified as for wild-type except the lysis, elution, low and high salt heparin buffers were changed to HEPES (pH 7.5) based buffers. The purified protein was then stored at -20 °C.

### *In vitro* methylation of the positive control and UTR pool transcripts

Purified positive control and UTR transcripts were refolded by heating at 95 °C for 2 min, then 85 °C for 5 min then was immediately placed on ice for 5 min. The refolding buffer (final concentration: 50 mM HEPES-KOH pH 7.5, 200 mM KOAc, 3 mM MgOAc) was added to the RNAs and further refolded for 37 °C for 20 min. In a 500 *μ*L reaction, 200 pmol of RNAs were added, along with 2 mM SAM, reaction buffer (final concentration: 50 mM Tris-HCl pH 7.5, 5 mM MgCl2, 5 % glycerol and 1.5 mM DTT) and varying concentration of NSUN2 (0, 0.4 and 2.0 *μ*M). The reaction was incubated for 1 hour at 37 °C and proteinaseK was added to digest NSUN2 for 10 min. The reaction was then acid phenol-chloroform extracted twice and purified using NEB RNA cleanup column.

### LC-MS/MS quantitation of the UTR transcripts

The unmethylated and methylated UTR pool (100 ng) were digested with benzonase (5 U/*μ*L; Millipore-sigma, E8263-5KU), phosphodiesterase (0.1 U/*μ*L; Millipore-sigma(P3243-1VL)), and alkaline phosphatase (1 U/*μ*L) in the digestion buffer (500 mM Tris-HCl (pH 6.5) and 10 mM MgCl_2_) for 3 hours at 37 °C.^30^ The digested samples were filtered through the 0.22 um Milex syringe filter (Millipore, SLGVR04NL) by centrifuging for 1 min at 10,000 x g. Mass spectrometric measurements were performed with a Shimadzu Scientific Instruments 8060 Triple-Quad LC-MS system, equipped with a Nexera LC-40D xs UHPLC, consisting of a CBM-40 Lite system controller, a DGU-405 degasser unit, two LC-40D XS UHPLC pumps, a SIL-40C XS autosampler and a Column Oven CTO-40S. UV data was collected with a Shimadzu Nexera HPLC/UHPLC Photodiode Array Detector SPD M-40 in the range of 190 – 800 nm. Mass spectra were subsequently recorded with the triple quadrupole TQ 8060 mass spectrometer. The samples were held at 4 °C in the autosampler compartment. The 10 *μ*L of the filtered sample was injected into a sample loop and separated on a Shim-pack GIST C18, 2 um, 2.1×50mm column (P/N 227-30001-02), equilibrated at 40 °C in a column oven.

### Bisulfite library preparation and sequencing

To generate bisulfite-treated library, about 30 pmol of methylated (low and high) and unmethylated RNA with different barcodes were resuspended in 15 *μ*L of water. 80 *μ*L of deionized formamide was added to the RNA sample and incubated for 5 min at 95 ℃, then kept on ice for at least 2 min. After denaturation, 104 *μ*L of freshly prepared 5 M sodium bisulfite (pH 5.0) and 1 *μ*L of 100 mM hydroquinone was added. The solution was incubated for 16 hours at 50 ℃, shaking at 1,000 rpm. The sample was then added to the pre-equilibrated (with water) NAP-5 column (Cytiva) and eluted with 1 mL of water. The sample was then desulfonated with equal volume of 2 M Tris buffer (pH 9.0), vortexed and incubated for 2 hours at 37 ℃ at 500 rpm. The desulfonated RNAs were then ethanol precipitated with 0.1 volume of 3 M Sodium Acetate (pH 5.5) and glycogen and washed with 70 % cold ethanol. The RNAs were then annealed to a reverse transcriptase primer by heating at 65 ℃ for 5 min then step down by 5 ℃ every 2 min to 45 ℃, then reverse transcribed with Induro reverse transcriptase at 60 ℃ for 1 hour (in 20 *μ*L reaction). The RNAs were digested with 1 M NaOH (2 *μ*L) for 20 min at 98 ℃, then neutralized with 2 *μ*L of 1 M HCl. The cDNA was then loaded on 8 % denauturing PAGE and stained with SybrGold to excise the band and extract it using DNA elution buffer. The cDNA was then ethanol precipitated, and adaptor ligated with the T4 ssRNA ligase I (NEB) using the manufacturer’s protocol. The reaction was then cleaned up using Dynabeads MyOne SILANE beads and resuspended in ∼ 30 *μ*L to prepare for the final library preparation. For the final library, the standard i5 and i7 primers were used to amplify, and the cycling condition was optimized to minimize PCR duplicates. The PCR products were cleaned up using Ampure XP beads, and then further gel purified to obtain clean library. The samples were analysed using Qubit and bioanalyzer. Once the quality of the library was confirmed, ∼ 2 nM was submitted for sequencing ∼173 M reads per replicate and sequenced via Novaseq pair-end 2×150 method.

### Processing bisulfite sequencing data and m^5^C site calling

The raw fastq files were first demultiplexed using Flexbar^30^. Files were then concatenated by experimental condition (absence of NSUN2, low NSUN2, and high NSUN2). Following concatenation, PCR duplicates were removed based on Unique Molecular Identifier (UMI) with clumpify tool from the BBMap suite as described previously^28, 31^. Prior to alignment, UMIs were removed using bbduk tool. Sequences were aligned to bisulfite-converted reference sequences, in which all cytosines were converted to thymidine using BBMap. The resulting SAM files were filtered with SAMtools to retain only reads with ≥ 95 % identity and were subsequently converted to BAM files for downstream analyses. Bam files were further processed to generate pileup files for calculating the percentage of T mismatches (representing the percentage of reads containing m^5^C), identifying mismatch locations, determining read depth, and performing motif analysis (± 5 nucleotides surrounding each mismatch). To call m^5^C sites, the pileup files were further processed to retain positions with a read depth of ≥ 100, a T-mismatch fraction of ≤ 0.1 in unmodified samples (to remove false positives), and a T-mismatch fraction of ≥ 0.4 fraction of T mismatch in modified samples.

### DMS-MaPseq and library preparation

RNA oligonucleotide pool carrying human 5′ UTR sequences were produced as described in “*In vitro* transcription of human 5’UTR pool” section. For DMS probing, 2 μg RNA was denatured by heating at 95°C for 2 minutes and folded by incubating in 300 mM sodium cacodylate for 10 minutes, adding 6 mM MgCl_2_ and additional 20-minute incubation at 37°C. RNA was treated with 3% DMS at 37°C for 2 minutes, and quenched with 30% volume of β-mercaptoethanol. For denatured control, RNA was incubated with 50% formamide and 4 mM EDTA at 95°C for 2 minutes prior to DMS treatment. RNAs were purified via ethanol precipitation and reverse-transcribed using Induro reverse transcriptase (NEB M0681) and primer: GTGACTGGAGTTCAGACGTGTGCTCTTCCGATCTGTCCTTGGTGCCCGAGTG. Libraries were prepared as described above and sequenced via Novaseq pair-end 2×150 method.

### DMS-MaPseq data processing

Raw fastq files from DMS MaPseq was processed as previously described for adaptor trimming, PCR duplex collapsing and UMI removal^28^. The processed reads were mapped to the pool sequences using STAR^31^. The following parameter is used: soloStrand = Forward; alignSJoverhangMin = 999; alignIntronMax = 1; alignIntronMin = 999. Mismatches to the reference sequence were labeled with MD tags using the SAMtools calmd function. The coverage and mutation rate for each position were calculated and averaged within replicates using a house-developed script described previously^28^. The sequences with a coverage of < 400 reads were removed from further analysis. For each sequence, the mutation rates at A/C positions were normalized to a 0-1 scale, while U/G positions were excluded. These normalized mutation rates were then used to predict base pairing probability for RNA structure prediction, as described below.

### RNA structure prediction

TurboFold, an algorithm that iteratively refines partition function calculations to estimate base-pairing probabilities for conserved RNA secondary structures, was used to predict the secondary structures of 101-nt windows surrounding m^5^C sites.^32^ DecoyFinder was then used to identify and remove structurally divergent subsequences, after which TurboFold was rerun to obtain refined structure predictions.^33^ The predicted structures were subsequently clustered using DIANA (Divisive Analysis Clustering) based on their Manhattan distances, and the medoid structure of each cluster was identified.^34^

For individual sequences, partition function calculations incorporating DMS probing data were performed, followed by maximum expected accuracy (MEA) structure prediction using MaxExpect.^35,36^ All analyses were conducted using software included in RNAstructure version 6.5.^37^

RNA secondary structure elements were identified using bpRNA.^38^ Multibranch loops were further divided into two categories: multibranch loops and isolated loops, with isolated loops defined as stem-loops that have no base pairs within 3 nt of the entire stem-loop.

### Cryo-EM structure determination of the NSUN2 (C271A)-mRNA complex

To generate NSUN2(C271A)-mRNA complex, the purified NSUN2-C271A was incubated with the *in* vitro transcribed 77-nt mRNA sequence (ENST00000316738; target cytosine in position 39) in 2:1 (mol to mol) ratio in presence of 100 *μ*M SAM and buffer (50 mM Tris-HCl pH 7.5, 5 mM MgCl_2_, 5 % glycerol, and 1.5 mM DTT) for 1 hour at 37 ℃. The RNA was selected based on high methylation rate determined by bisulfite sequencing and stability of the NSUN2-mRNA complex. The sequence was truncated to 77 nt to decrease flexibility and improve the resolution of the complex. The sample was loaded onto a Superdex 200 Increase 10/300 GL column (Cytiva) equilibrated with buffer (20 mM HEPES-KOH pH 7.5, 200 mM NaCl, 2 mM MgCl_2_, 1 mM DTT). Peak fractions containing both protein and mRNA were collected and concentrated in a 30 K Amicon Ultra-0.5 concentrator (Millipore) to a final concentration of 3.8 mg/mL as determined by the Qubit Protein Quantification kit (Thermo Fisher Scientific).

The sample was applied to 300-mesh R2/1 Quantifoil Cu grids (Quantifoil Micro Tools GmbH), glow-discharged for 30 s at 25 mA using a GloQube Plus Glow Discharge System (Quorum Technologies). After 40 s-incubation with 3.5 *μ*L of the sample applied, the grid was blotted for 4 s and plunge frozen in liquid ethane using a Vitrobot Mark IV (Thermo Fisher Scientific) at 4°C with 100% chamber humidity. Cryo-EM data were collected with SerialEM^39^ on a 200 kV Glacios transmission electron microscope (Thermo Fisher Scientific) and a K3 direct electron detector (Gatan). A total of 8,221 movies were acquired with a target defocus range of -1.1 to -2.3 *μ*m and four exposures per hole. Each movie consisted of 50 frames recorded in super-resolution mode at a physical pixel size of 0.868 Å, corresponding to a total electron dose of 51.53 e^−^ Å^−2^.

Raw movies were pre-processed in CryoSPARC Live^40^, including motion correction, Fourier cropping by a factor of 2, and contrast transfer function (CTF) estimation^41^. All subsequent image processing steps were performed in CryoSPARC v4^40,42^. Particle picks from blob picker were extracted with a box size of 180 × 180 pixels using 2-fold binning, resulting in a total of 15,821,686 particles. Iterative 2D classification was used to clean particles, yielding 951,948 high-quality particles for *ab initio* reconstruction. The remaining particles were subjected to additional 2D classification, from which 915,274 particles displaying potential RNA and protein features were also selected. The combined 1,867,222 particles were subsequently re-extracted with a box size of 336 × 336 pixels at the original pixel size (0.868 Å) and subjected to heterogeneous refinement into six classes. The class containing clear protein and mRNA features was selected for additional rounds of heterogeneous refinement to further remove poorly resolved regions. Final non-uniform refinement using 349,221 particles yielded a reconstruction at 3.51 Å resolution. This map resolved the NSUN2 protein and two mRNA duplexes, as well as additional density near the C-terminal domain of NSUN2 that could not be confidently assigned but most likely corresponds to the remaining portion of the mRNA. To further improve the map, a mask encompassing NSUN2 with two resolved RNA duplexes was generated in UCSF ChimeraX^43^ and used for local refinement, improving the resolution to 3.47 Å. Since particles adopted preferred orientations on the EM grid, the final reconstruction is anisotropic, which reduces overall map quality. The final map was post-processed using DeepEMhancer.^44^

### Model building

The NSUN2 protein chain from a published high-resolution structure of the NSUN2-tRNA complex (PDB 9Z2N)^25^ was docked into the cryo-EM map using UCSF ChimeraX^43^ and used as initial model for manual rebuilding in COOT^45^ to adjust local fitting. Building the mRNA was challenged by map anisotropy. Nonetheless, two RNA duplexes could be localized in the map and built based on secondary structure predictions of the RNA sequence, as described in the methods, as well as the region adjacent to the methylated cytidine. We refrained from building other RNA regions due to poor map quality. The protein-RNA model was subjected to real-space refinement in PHENIX^46, 47^ against the locally refined 3.47 Å cryo-EM map, with Ramachandran and secondary structure restraints applied to the protein and RNA. The final model geometry was validated using MolProbity^48^ (Supplemental Table S1).

## RESULTS

### NSUN2 dose-dependently modifies thousands of human mRNAs

NSUN2 overexpression is common in cancer, but how this reshapes the mRNA methylation landscape remains largely unknown in part due to technical limitations in precise control of NSUN2 levels in cells and tissues. We therefore developed an *in vitro* biochemical strategy to identify dose-dependent differences in NSUN2 mRNA methylation (Figure 1A). First, we designed a suitable library of potential mRNA substrates. In cells, NSUN2’s mRNA targets are highly enriched in 5′-UTRs and early coding sequences (Supplementary Figure 1A).^49^ This enrichment is notable given 3′-end read bias in poly(A)-selected RNA sequencing which, in combination with RNA-degrading chemical treatments used to detect m^5^C methylation (*i.e.*, bisulfite), limits information about sites near the 5′ end particularly in low-abundance transcripts.^4,16,19,50^ Indeed, ∼18 - 32% of 5′-UTR cytidines lack sufficient read coverage to assess methylation status in published bisulfite sequencing data.^4,16^ To address these limitations, and to focus sequencing depth on the mRNA region where NSUN2 preferentially targets, we developed a DNA-oligo pool comprising the first 260 nucleotides of more than 32,000 human mRNA sequences from 14,000 genes. This pool included alternative 5′-UTR isoforms and differentially expressed mRNAs from 8 tissue types^28,29^ to enable simultaneous assessment of dose-dependent methylation across transcripts with diverse expression patterns and tissue specificity. The mRNA library was synthesized by *in vitro* transcription of the DNA pool using T7 RNA polymerase with co-transcriptional capping to recapitulate native mRNA 5′ ends (Figure 1A).

**Figure 1:**
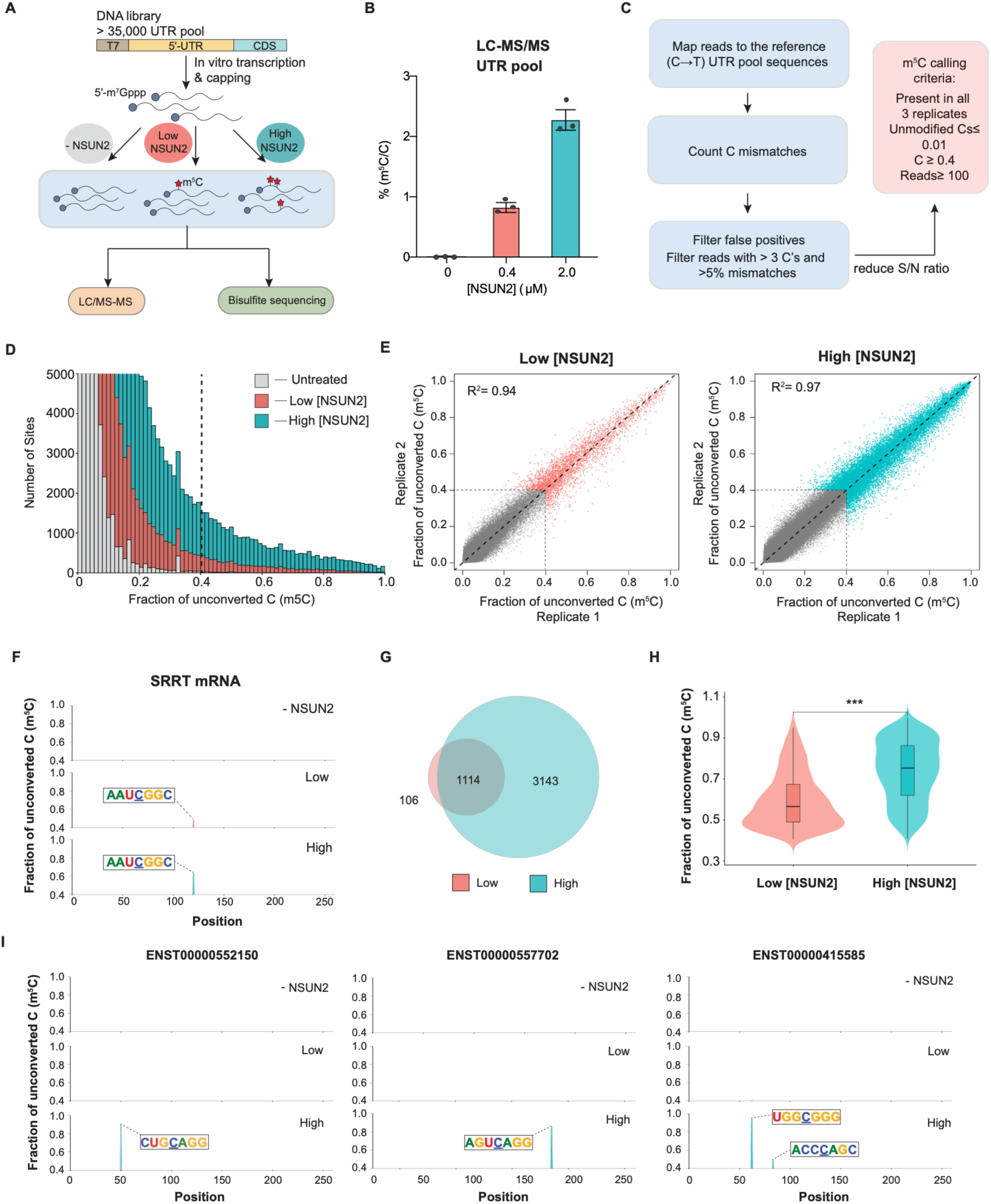
NSUN2 modifies thousands of human mRNA within 5’-UTRs in a dose-dependent manner. A) Methylation and m^5^C detection in 5’-UTR pool workflow B) Bulk quantitation of m^5^C nucleosides of the methylated UTR transcripts using LC/MS-MS. C) m^5^C site calling pipeline on the bisulfite-treated methylated and unmodified 5’-UTR pool library. D) Distribution of the total number of sites with unconverted cytosines at varying concentrations of NSUN2. E) Correlation plot of two independent replicates: fraction of unconverted C’s in the absence and presence of varying concentrations of NSUN2 (0.4 and 2.0 *μ*M) F) Validation of methylation on the known mRNA (SRRT) using bisulfite sequencing G) Venn diagram showing unique gene targets in low (0.4 *μ*M) and high (2.0 *μ*M) NSUN2 concentration H) Violin plot comparing methylation level at low and high NSUN2 concentrations of the intersecting target sites (1114 gene targets; p < 2.22 e-16) I) Fraction of unconverted C (m^5^C) plotted across all positions for three representative UTR transcripts: ENST00000552150, ENST00000557702 and ENST00000415585.

To methylate these transcripts, we purified full-length human NSUN2 from *E. coli* (Supplementary Figure 1B, 1C). We validated its methylation activity using LC-MS/MS on positive control mRNAs with known m^5^C sites^4^ (Supplementary Figure 1D). To assess NSUN2’s ability to target transcripts in the mRNA pool, we additionally used LC-MS/MS to quantify m^5^C after incubating the pool with NSUN2 and SAM. In the absence of enzyme, m^5^C was undetectable as expected, and we observed a clear dose-dependent increase in m^5^C with increasing NSUN2 concentration (Figure 1B, Supplementary Figure 1E). Based on an ∼5-fold interquartile range of NSUN2 mRNA expression among tumors of the same type in the TCGA and benchmarked against an estimated NSUN2 protein concentration of 1.3 μM in HEK293T cells, we selected 0.4 and 2.0 μM NSUN2 as low and high concentrations to test.

To identify dose-sensitive mRNA substrates, we treated the pool with increasing NSUN2 concentrations and performed bisulfite sequencing, which allows identification of m^5^C sites at single-nucleotide resolution.^19,51^ In the presence of bisulfite, all cytosines will be converted to uracil except for the methylated cytosines. Thus, unconverted cytosines mark bona fide m^5^C sites as methylation by preventing bisulfite-mediated deamination to uracil, and the fraction of unconverted C corresponds to the fraction methylated.^19^ Reads were aligned to the C-to-T converted pool reference sequences, and for each transcript we quantified the fraction of unconverted cytosines (Figure 1C). We used the observed fraction of unconverted cytosines in the absence of any methylation (grey; Figure 1D) to establish stringent filtering criteria to remove false positives. The presence of reproducible unconverted cytosines after bisulfite treatment is consistent with the limited ability of bisulfite to access cytosines in stable secondary RNA structures.^51–54,19^

For robust m^5^C site calling, we removed reads containing more than three unconverted cytosines and reads with an overall mismatch rate greater than 5%. We then counted mismatches at each position and required that the candidate site be called in all three independent biological replicates. In addition, we required a minimum read depth of 100 per transcript, an unconverted-cytosine rate below 0.01 at the target site in the absence of NSUN2, and an unconverted-cytosine rate above 0.4 at the same site in the presence of NSUN2 (Figure 1C). At both low (0.4 μM) and high (2.0 μM) NSUN2 concentrations, we observed an increased number of unconverted cytosines, consistent with NSUN2-driven m^5^C installations (Figure 1D, 1E). These data indicate that NSUN2 installs m^5^C sites in a dose-dependent manner, with new methylation targets emerging at high NSUN2 levels. Site-specific methylation efficiency was highly reproducible based on the unconverted-cytosine fractions between two independent replicates (R^2^=0.94 - 0.97, Figure 1E). Applying the same filtering criteria to a control transcript with a known m^5^C site (*SRRT*_Chr7:100881346)^4^ spiked into the mRNA pool detected m^5^C at the expected location with an apparent increase in methylation from approximately 0.45 to 0.6 as NSUN2 concentration increased (Figure 1F).

By deep sequencing of mRNA 5′ transcript regions, we identified thousands of unique methylated sites including from lowly expressed genes and alternative 5′-UTR isoforms that have not been previously analysed for m^5^C.^49^ Under low NSUN2 condition, we detected 1,220 distinct targets, whereas 3,143 targets were uniquely detected under high NSUN2 conditions (Figure 1G). At a higher NSUN2 concentration, methylation levels increased significantly among shared 1,114 targets and many new methylation sites emerged (Figure 1G, 1H, 1I and Supplementary Table S2). Given the association between elevated NSUN2 and cancer progression, we compared the dose-dependent mRNA targets to a curated list of cancer genes, identifying 60 tumor suppressor genes and 72 oncogenes unique to the high NSUN2 condition (Supplemental Table S3). In HeLa cells, which express relatively high levels of NSUN2, NSUN2 target mRNAs had significantly longer half-lives compared to all mRNAs (Supplementary Figure 1F), consistent with a stabilizing role for m^5^C. By contrast, their translational efficiency illustrated moderate repression in translation efficiency as a group (Supplementary Figure 1G). Together, these results support that a fivefold increase in NSUN2 concentration—a range that is commensurate with observed differences in NSUN2 expression in tumors—enables broad changes in the mRNA m^5^C landscape.

### mRNA structure is a primary determinant of methylation efficiency

We next sought to identify the mRNA features that determine if a target can be efficiently methylated at low NSUN2 or only at higher concentrations. Motif analysis revealed enrichment of CRGG sequence (C = methylated cytosine, R = A or G) context among m^5^C sites in both low and high NSUN2 conditions (Figure 2A, Supplementary Figure 2A). However, methylation levels did not differ substantially across motif classes (Supplementary Figure 2C). Furthermore, the pool of potential NSUN2 substrates contained more than 80,000 CRGG motifs, of which only 5 to 12 % were methylated, indicating that sequence context alone is insufficient for methylation (Figure 2B). Among tRNA targets, which NSUN2 specifically methylates at positions C34 and C48 – C50,^55–57^ the target cytosine is in a different sequence context (C(C/G)(C/U)GG) lacking enrichment for purines at +1 and +2 (Figure 2C). This provides a rationale that RNA elements beyond sequence drive methylation. Consistently, a recent cryo-EM structure revealed that NSUN2 interacts with a dual-stem RNA element in tRNAs^25^ and there is a tendency for m^5^C to be present at the 5′ end of short stem-loop structures in mRNAs.^50^

**Figure 2:**
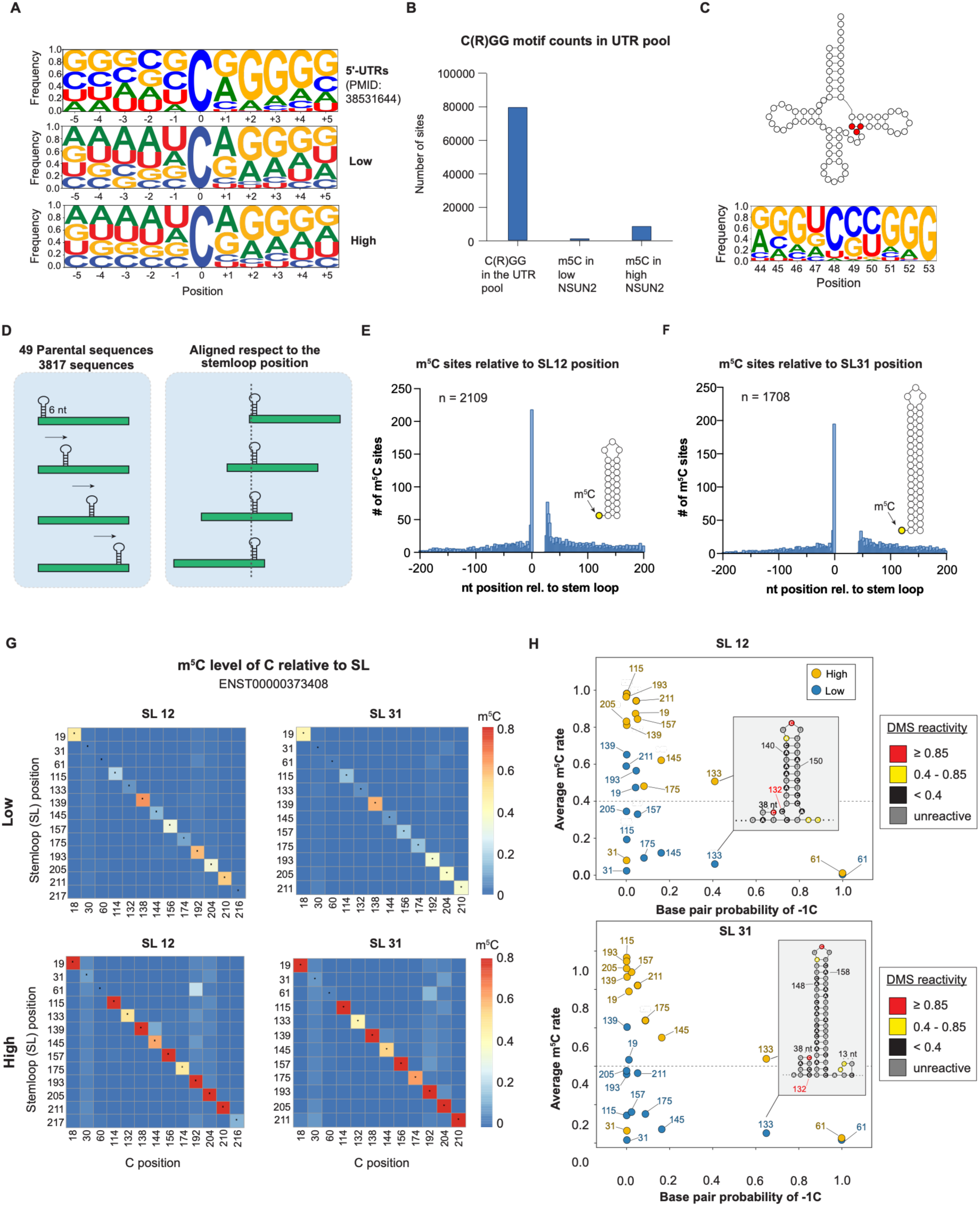
A single synthetic stem loop is sufficient to drive m^5^C methylation. A) Motif analysis of the called m^5^C sites in the union-set mRNA 5’UTRs^49^ comparing transcripts from the low- vs. high-NSUN2-treated UTR pool. B) Plot of total number of CRGG sites in the UTR pool, and the number of m^5^C sites in the low and high NSUN2 concentrations. C) NSUN2 tRNA targets have different sequence motif compared to the mRNA targets. D) A schematic showing systematic insertion of synthetic stem loops of -12 and -31 kcal/mol every 6 nucleotides in 49 parental transcripts. Schematic of aligning sequences with respect to the stem loop position E-F) Distribution of m^5^C sites with respect to the stem loop position. G) Representative heatmaps showing the extent of methylation at cytosine positions 1 nucleotide upstream from stem loop 12 or 31 inserted in ENST00000373408 transcript. H) Base pair probability of the cytosine located 1 nucleotide upstream of the inserted stem loop (SL12 and SL31) against the methylation efficiency. Inset shows a DMS-based structure of SL12 and SL31 positioned at 133.

To investigate whether RNA structure indeed mediates NSUN2–mRNA methylation, we examined methylation pattern in a pool of RNAs into which we inserted a single synthetic stem. To generate this synthetic stem pool, we selected 49 relatively unstructured 5′-UTRs and inserted a synthetic stem-loop (ΔG = -12 kcal/mol or -31 kcal/mol) containing a ‘GG’ motif at the base of the stem positioned at 6-nucleotide intervals (Figure 2D). This generated a pool of 3,591 transcripts containing well-defined stem-loops in different flanking sequence contexts. We then aligned the sequences relative to the stem-loop and measured the frequency of methylation at each nucleotide (Figure 2E). We observed a strong accumulation of m^5^C signal one nucleotide upstream of both synthetic stems (Figure 2E, 2F). This indicates that a single stem-loop can guide NSUN2 to recognize the target mRNA and promote methylation of the adjacent cytosine on the 5′ side.

We quantified the methylation efficiency of cytosines positioned adjacent to the synthetic stems and found that not all cytosines were methylated to the same extent. For example, in the ENST00000373408 parent transcript cytosines were not methylated when the stem-loops were inserted at positions 31, 61 and 217 for the stem-loop with -12 kcal/mol (SL12) and at positions 31 and 61 for the stem-loop with -31 kcal/mol (SL31) (Figure 2G). This prompted us to examine base-pairing probability of the target C (Figure 2H) as well as the potential to form additional local structures (Supplementary Figure 2B-2E), using RNA secondary structure predictions informed by dimethyl sulfate (DMS) mutational profiling. DMS selectively methylates unpaired adenines and cytosines, providing information about RNA folding that can be read by RNA-seq.^58^ Using DMS reactivity to restrain RNA secondary-structure predictions, we found that poorly methylated C’s in positions 30 and 60 were in proximity (within 3 nt) to an upstream base-paired region (Supplementary Figure 2B) and the C at position 60 especially had highly base-pairing probability (Figure 2H). We then closely examined the predicted structures of SL12 or 31 at position 61 and found that the target C became part of an extended stem formed by pairing a GG upstream of the target position with a UC downstream of SL12 or 31 (Supplementary Figure 2D, 2E). At position 31, the DMS-guided structure suggests that the poorly methylated C is in a small bulge, with stable base pairs within 3 nucleotides of the site, which may restrict NSUN2 accessibility and reduce methylation efficiency (Supplementary Figure 2D, 2E). In highly methylated constructs, such as SL position 139, the cytosine was positioned in a more extended accessible region with high DMS reactivity (Supplementary Figure 2D, 2E). Therefore, NSUN2 appears to preferentially target C’s that are accessible and structurally isolated from proximal upstream RNA structures. At higher NSUN2 concentrations, less structurally favourable sites such as SL position 133 become methylated (Figure 2H; inset). These findings demonstrate that inserting a single stable stem is sufficient to drive methylation, but the local structures surrounding the cytosine and the concentration of NSUN2 determine methylation efficiency.

### NSUN2 targets single stem-loop structures in a variety of local structural contexts

Knowing that local differences in RNA secondary structure affect dose-dependent methylation, we further investigated NSUN2 activity towards cytosines within more varied natural mRNA secondary structures. Examining the DMS-restrained predicted base-pairing frequency within ± 50 nucleotides (nt) relative to the m^5^C site across all endogenous transcripts in the pool revealed relatively high base-paring frequency immediately downstream of sites methylated under either the low or high NSUN2 condition (Figure 3A), consistent with the methylation profile upstream of the synthetic stem-loops. We then grouped sequences into clusters based on the similarity of their DMS-restrained predicted base-pairing within 50 nt. For each cluster, we selected a representative sequence whose predicted base-pairing was most similar overall to that of the other sequences in that cluster. The predicted structures of these representative sequences suggest that m^5^C is most often positioned upstream of a stem-loop or at its base. (Figure 3B, Supplementary Figure 3A, 3B).

**Figure 3:**
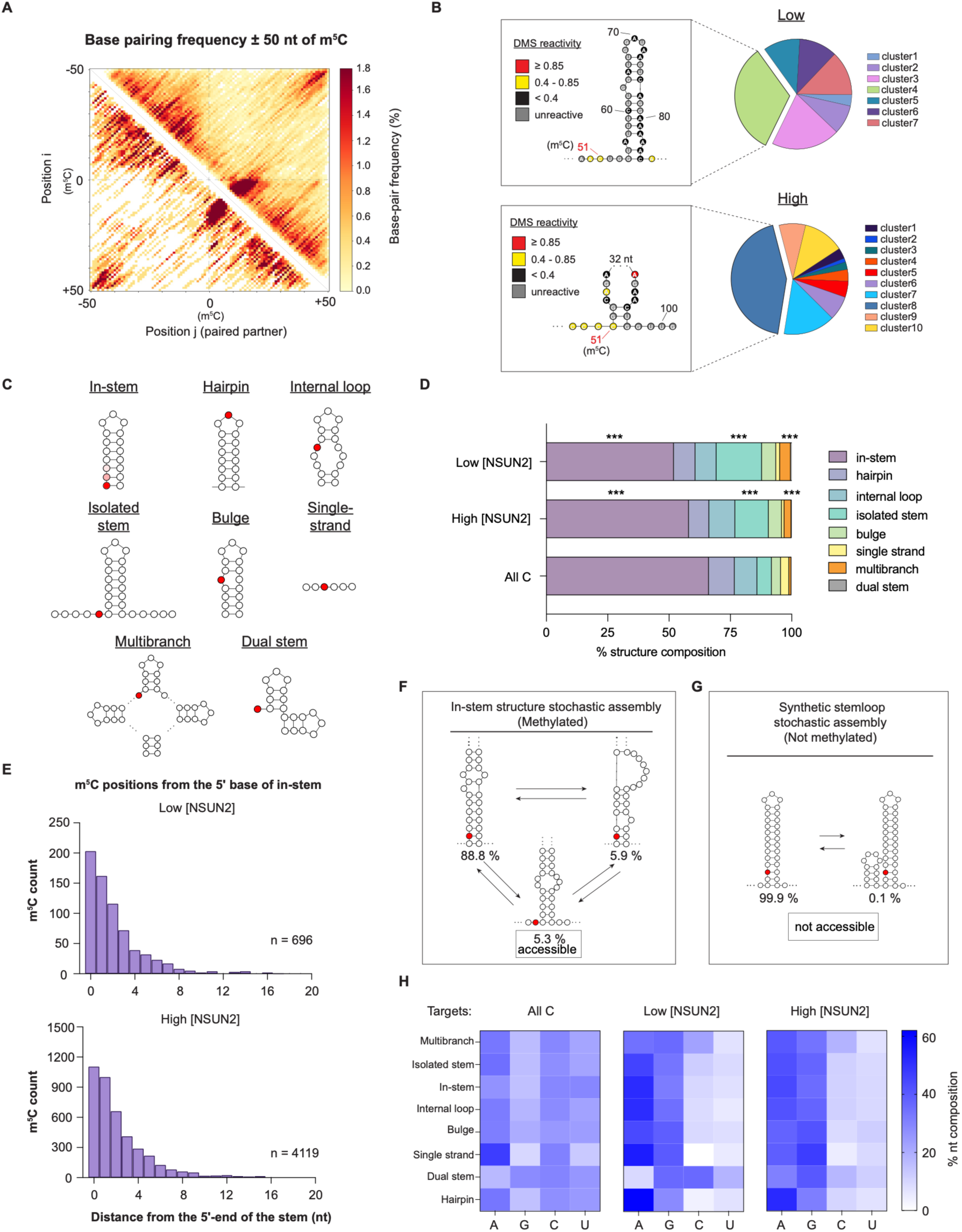
NSUN2 recognizes diverse secondary mRNA structures. A) Heatmap showing base-pairing frequency at each position across all methylated transcripts (position 0 denotes the m^5^C site). Red indicates higher base-pairing frequency within ±50 nucleotides of the m^5^C site. The lower left triangle represents the low NSUN2 condition, and the upper right triangle represents the high NSUN2 condition. B) Structural representations within 50 nt of the m^5^C site under low and high conditions. C) NSUN2-targeted RNA global secondary structural classes. Red indicates the likelihood of an m^5^C site. D) Percent composition of different RNA structural types near the m^5^C. Differences in structural composition were most significant in isolated stem (p << 0.001), multibranch (p << 0.001), and in-stem structures (p << 0.001) compared with the overall UTR pool. Statistical significance was assessed using a two-sided Chi-squared test. E) Histogram of m^5^C positions measured from the 5’ base of the stem. F) Stochastic assembly of an in-stem structure and G) stochastic assembly of a synthetic stem loop. H) Percent composition of each nucleotide adjacent to all C or m^5^C sites within each structural category

We then examined various RNA secondary structure classes (Figure 3C) to determine which structures are preferentially targeted by NSUN2 and whether methylation is dose-dependent for some structural contexts. The cytosines methylated at low NSUN2 concentration were biased to occur in multibranch or isolated stems compared to the disposition of all cytosines in the library, with the target cytosine (red filled circle) located upstream of the stem (Figure 3C, D). We also identified NSUN2 targets in unstructured regions within hairpin, internal loop, and bulge contexts, demonstrating that NSUN2 can recognize a wide range of structural features, provided the target site is accessible and there is a stem downstream. The dual-stem structure described for tRNA targets^25^ comprised less than 1 % of all mRNA target structures (Figure 3D). We were initially surprised to find many target cytosines located within predicted stems (in-stem; Figure 3D), given the results with extended artificial SLs that prevented methylation (Supplementary Figure 2D and 2E). However, most sites in the in-stem class were located near the base of the stem, within 3 nt of the 5′ stem base (Figure 3E), where they have a higher probability of becoming unpaired in suboptimal secondary structures.^35, 59^ To illustrate this, we selected an example of an in-stem target and performed stochastic sampling to generate 1,000 structures.^34^ We observed that 5.4 % of the population exhibited opening of stem base pairs, forming a bulge or single-stranded region (Figure 3F). In contrast, alternative structures were observed infrequently (0.1 %) for a similarly sampled synthetic stem-loop and the target cytosine remained base-paired (Figure 3G), thereby hindering NSUN2 access to the site. The range of methylation efficiencies observed within each structure class (Supplementary Figure 3C) may partially reflect differences in the fraction of RNA molecules within the population that adopt a fold conducive to methylation by NSUN2.

Finally, we asked whether the global preference for purines downstream of the target cytosine was consistent across different structural contexts. In most contexts, methylated sites exhibited a strong enrichment of purines downstream of the target site, with further enrichment for A > G among targets methylated at low NSUN2 concentration (Figure 3H). The dual-stem context was a notable exception in showing enrichment for C and G at the +1 position, particularly at low NSUN concentration. Interestingly, the flanking nucleotide composition of these mRNA sites mimicked tRNA sites (Figure 3H and 2C), which they also resemble structurally. Overall, our characterization of RNA structure and sequence effects across 4,363 NSUN2 mRNA targets with differing dose-responsive methylation efficiencies highlight the importance of a single downstream stem positioned adjacent to a structurally accessible C. mRNAs that infrequently sample such conformations become methylated only at high concentrations of NSUN2.

### Cryo-EM structure of NSUN2 with an mRNA target reveals similar interactions as tRNA, but with more flexibility in the region upstream of the target C

Given the diversity of mRNA structures that could be efficiently methylated by NSUN2, and the observation that very few mRNA targets formed stable dual stems, we sought structural characterization of an NSUN2-mRNA complex. Similar to structural studies of NSUN2 with tRNA substrates^25–27^, we mutated one of the catalytic cysteines (C271) to alanine to capture a covalently trapped NSUN2-mRNA complex (Supplementary Figure 4A, B). Among several mRNA candidates that showed high methylation efficiency, we selected the *EFCAB11* RNA (ENST00000316738; target cytosine in position 39) with a multibranched structure because it formed the most stable covalent complex as assessed by SDS-PAGE (Supplementary Figure 4C). We assembled the NSUN2-mRNA complex (Supplementary Figure 4D) and solved its cryo-EM structure at 3.5 Å resolution (Figure 4A, Supplementary Figure 4E-K). Two RNA duplexes could be resolved in the map (Figure 4B). The two sugar-phosphate backbones of duplex 2 interact with the N-terminal domain (NTD) (residues 36 – 163) in a defined orientation, positioning the target cytosine 5′ of duplex 2 in the active site (Figure 4C, 4D). Thereby, the RNA duplex geometry helps select the target cytosine for methylation, which is consistent with our high-throughput data on the distribution of NUSN2-modified mRNA sites.

**Figure 4.**
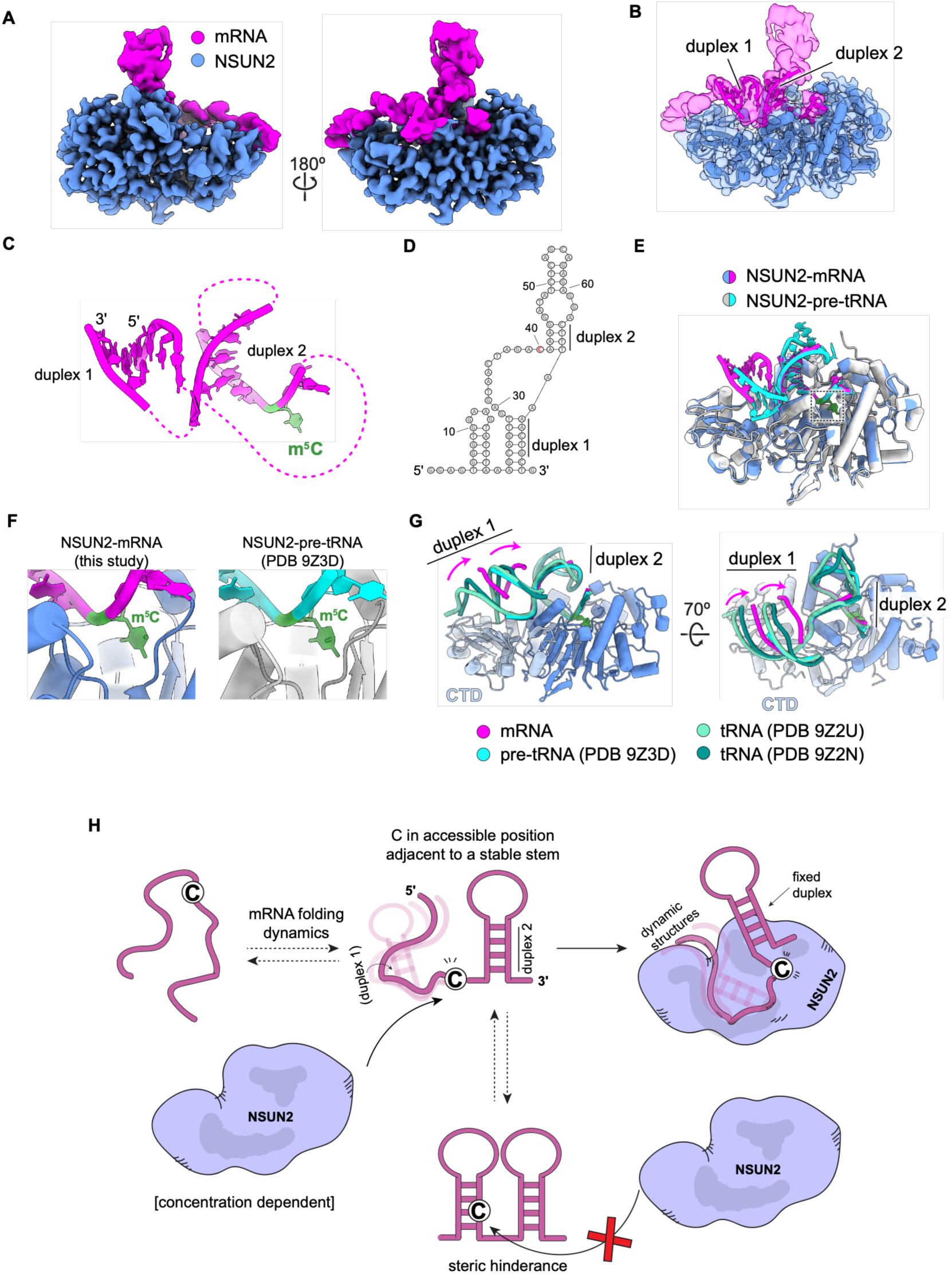
Cryo-EM structure of an NSUN2-mRNA complex. A) Sharpened cryo-EM map of the complex. B) Cryo-EM map (transparent) with docked model. C) Model of the mRNA built into the cryo-EM map. Dashed lines indicate flexible or poorly resolved RNA regions. D) RNA secondary structure prediction of *EFCAB11* RNA (ENST00000316738; target cytosine in position 39) E) Superposition of the NSUN2-mRNA (this study) and NSUN2-pre-tRNA (PDB 9Z3D)^25^ structures. F) Zoomed views of the boxed region in (E) showing the 5-methylcytosine (m^5^C) modification site. G) Comparison of RNA duplex positions in mRNA- and tRNA-bound NSUN2 structures (PDBs 9Z3D, 9Z2U, and 9Z2N)^25^. Duplex 1 in the mRNA is repositioned compared to the tRNA and pre-tRNA, moving away from the NSUN2’s C-terminal domain (CTD). For clarity, only NSUN2 from the mRNA-bound complex (this study) is shown. H) Model demonstrating NSUN2-mRNA recognition in a dose-dependent manner. A stem loop downstream of the target C (duplex 2) serves as a key to fix cytosine in the active site. NSUN2 can recognize variety of structures upstream of the target cytosine, as long as the target is accessible. However, if the cytosine is located inside of a stable stem loop, NSUN2 will not be able to recognize and position the cytosine for successful methylation.

To understand how NSUN2 can accommodate diverse RNA structures and how NSUN2 interacts with mRNA distinctly from tRNA, we superposed an NSUN2-pre-tRNA complex structure (PDB 9Z3D)^25^ with our NSUN2-mRNA complex structure. While the NSUN2 protein conformations were almost identical in both structures, differences were observed in the RNA configurations (Figure 4E). Four base pairs of the stem immediately downstream of the target cytosine (duplex 2) adopt a conformation similar to the corresponding region in the NSUN2-pre-tRNA structure. Likewise, the target cytosine is base-flipped into the active site (Figure 4F). However, duplex 1 of the mRNA shifted away from the NSUN2 CTD relative to its position in the NSUN2-pre-tRNA and NSUN2-tRNA complexes (Figure 4G). The conserved positioning of duplex 2 preserves the geometry required for target cytosine methylation, suggesting that duplex 2 plays a more critical role in anchoring and selecting the target cytosine than duplex 1. These structural observations are consistent with our synthetic stem-induced methylation data, which show that a single downstream stem serves as an anchoring point to guide NSUN2 in methylating the cytosine specifically located at the base of the stem. Taken together, our data demonstrate NSUN2’s ability to target a broad range of mRNAs and support that the minimum requirement is a short base-paired region downstream of the target cytosine. Dose-dependent differences in mRNA methylation efficiency can arise from differences in local RNA secondary structure, including the stability of the downstream stem and the accessibility of the target cytosine (Figure 4H).

## DISCUSSION

Here, we have defined a landscape of dose-responsive NSUN2 mRNA substrates and elucidated key molecular mechanisms underlying NSUN2–mRNA recognition (Figure 4H). Our high-throughput methylation profiling and DMS-restrained structure predictions demonstrated that NSUN2 targets a broad spectrum of mRNA secondary structures. We further showed that increasing the concentration of NSUN2 enables methylation of substrates that adopt less favorable conformations. Most of the targeted structures share a common feature of a short base-paired region downstream of the target cytosine that serves as an anchor, guiding NSUN2 to an accessible cytosine. Although this core RNA structural element resembles the downstream part of the tRNA recognition element defined in recent structural studies^25–27^, our cryo-EM structure of an NSUN2-mRNA complex reveal differences between mRNA and tRNA substrate recognition. This suggests the possibility of therapeutically inhibiting dysregulated mRNA methylation in tumors that overexpress NSUN2 while preserving normal tRNA methylation.

Our structural and biochemical data support the importance of a stem structure immediately downstream of the target cytosine. As shown by our cryo-EM structure of an NSUN2-mRNA complex, NSUN2 recognizes RNAs by interacting through its NTD with a base-paired region of approximately four base pairs. This mode of target engagement is also observed in structures of NSUN2 with tRNA substrates.^25–27^ However, the upstream stem in the dual-stem structure described for tRNA targets^25^ appears to be dispensable for mRNA methylation. In support, we find that inserting a single well-folded stem-loop is sufficient to direct efficient methylation of cytosines positioned 5′ of the stem base.

When NSUN2 levels are elevated in cancer cells, our data suggest that NSUN2 can target mRNAs excessively by methylating RNA conformations that occur infrequently. Consistent with this model, in many dose-sensitive endogenous mRNA substrates the target cytosines were predicted to reside within a stem, near its base. Stochastic sampling supports that a subset of the RNA structural ensemble may adopt conformations in which the stem-loop partially opens, allowing NSUN2 to access the target site. By contrast, when a stem-loop is tightly constrained, as in the synthetic stem-loops tested in this study, it is less likely to have open conformations, thereby restricting NSUN2 methylation to accessible cytosines located 5′ to the base of the stem. Due the dynamic nature of RNA folding,^59,60^ higher NSUN2 concentrations increase the likelihood of NSUN2 productively encountering a transiently accessible cytosine adjacent to a downstream stem or base-paired region.

Our results identified 4,363 dose-sensitive mRNA targets of NSUN2 including known oncogenes. Hypermethylation of mRNAs in tumors with elevated NSUN2 may increase the production of cancer-related proteins through the activity of m^5^C reader proteins, such as ALYREF and YBX1, which bind methylated RNAs and increase their half-lives.^3,6^ Therapeutic strategies aimed at reducing NSUN2-mediated mRNA hypermethylation would ideally preserve its function in tRNA methylation to avoid toxicity to healthy cells. Our study shows that a short base-paired region downstream of the target cytosine is critical to guide NSUN2 to its mRNA targets. Disrupting the stable stem adjacent to the target cytosine or blocking cytosine accessibility with antisense oligonucleotides^61^ may therefore represent promising targeted therapeutic approaches.

## LIMITATIONS OF THE STUDY

This study defines the molecular mechanism of NSUN2-mRNA target recognition in a dose-dependence manner. However, the mRNA pool we used is primarily focused on the 5’-UTRs, because m^5^C sites in those regions are less well characterized due to the 3’-end bias of full-length mRNA sequencing. Although we captured thousands of uncharacterized sites in the 5’-UTRs, these sites should be validated using 5’-end capture mRNA sequencing in cells. Our study shows that NSUN2 recognizes a single stem as an anchorage point; however, obtaining full-length mRNA structures will be crucial for defining other possible contacts or *cis*-regulatory factors in target methylation.

## Lead Contact

Requests for resources, reagents, or information should be directed to Wendy V. Gilbert

## Data and code availability

Raw and analysed data from the high-throughput sequencing experiments have been deposited on the GEO under accession number GSE356229. These data will be available as the data of publication.

## ACKNOWLEDGEMENTS

We greatly appreciate all the members of the Gilbert lab members for the feedback and discussion for the manuscript. We thank Drs. Franziska Bleichert and Ran Yang for their feedback and cryo-EM structure determination. This work is supported by the US National Institutes of Health (5F32CA306485-02 to H.H. R35GM158287 to F.B.) and US National Science Foundation (2330451). We thank Dr. Fabian S. Menges for guidance for technical support and assistance with mass spectrometry. Mass spectrometry data were collected at the Yale University Chemical and Biophysical Instrumentation Center (RRID:SCR_021738) using university-funded instrumentation.

## AUTHOR CONTRIBUTIONS

H.H. and W.V.G. conceived the project. H.H., J.K., and R.Y. performed experiments. H.H., M.Z., K.S.A., D.J. analysed high-throughput sequencing data. W.V.G. and F.B. supervised the study. H.H. wrote the first draft of the manuscript. All authors discussed the results and edited the manuscript.

## Declaration of Interests

The authors declare no competing interests.

---

**Supplementary Figure 1:**
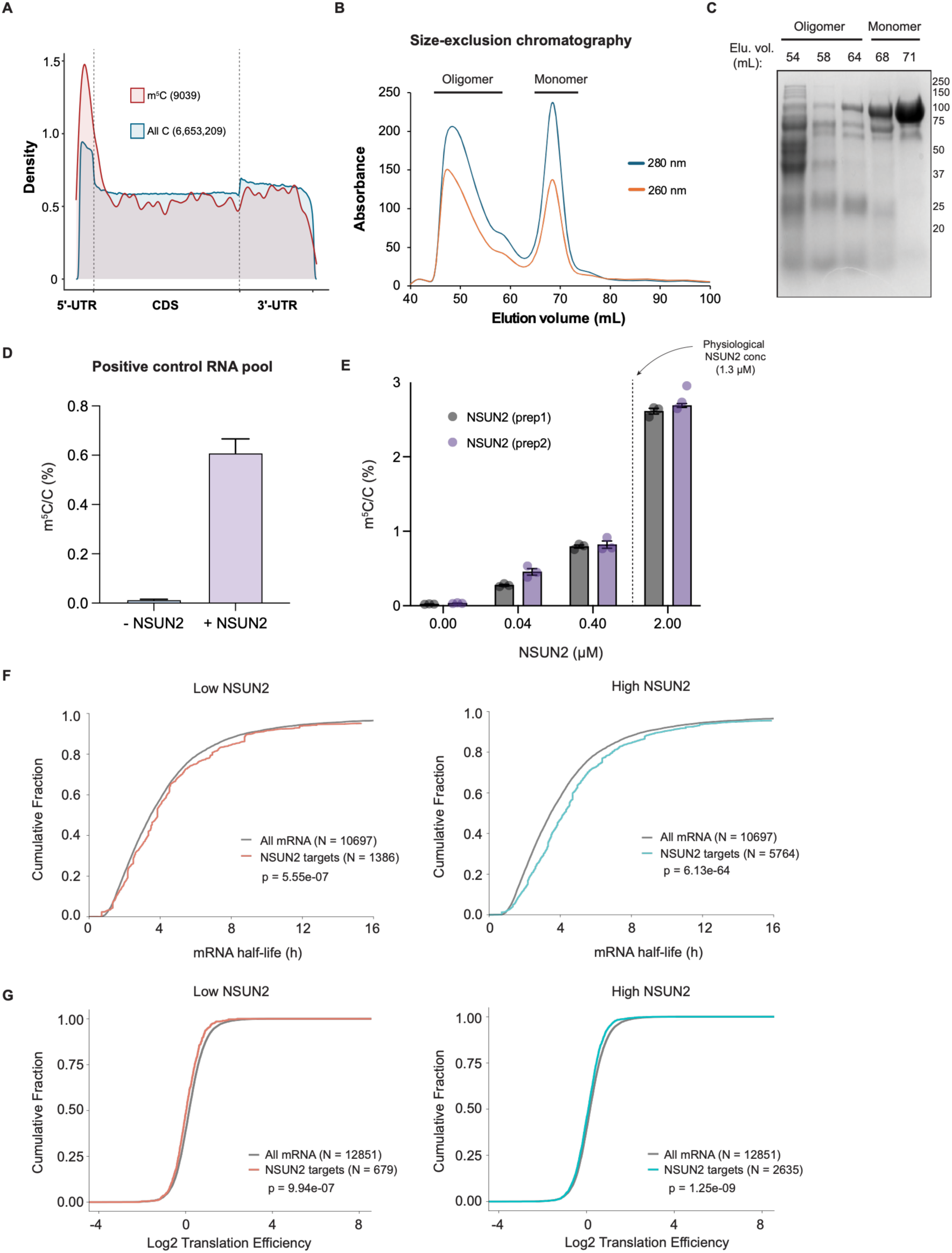
NSUN2 purification and methylation activity validation. A) Meta density plot of m^5^C and all C’s in the target transcripts from the combined dataset^49^ B) Size-exclusion chromatography of wildtype NSUN2. Two distinct peaks demonstrate oligomeric (left) and monomeric (right) forms of NSUN2 C) 10 % SDS-PAGE analysis of the indicated eluted fraction D) LC-MS/MS quantitation of m^5^C nucleosides in the unmethylated and methylated positive control RNA pools E) LC-MS/MS quantification of m^5^C nucleosides of the UTR pool treated with varying NSUN2 concentrations using two independently prepared protein batches. The physiological NSUN2 concentration (1.3 *μ*M) was obtained from the OpenCell database^62^ F) Cumulative distribution plot comparing transcripts with identified m^5^C sites to the full HeLa transcriptome from GEO (GSE49339).^63^ G) Cumulative distribution plot of translation efficiency of the m^5^C target mRNAs to the full HeLa transcriptome (GSE49339). ^63^

**Supplementary Figure 2:**
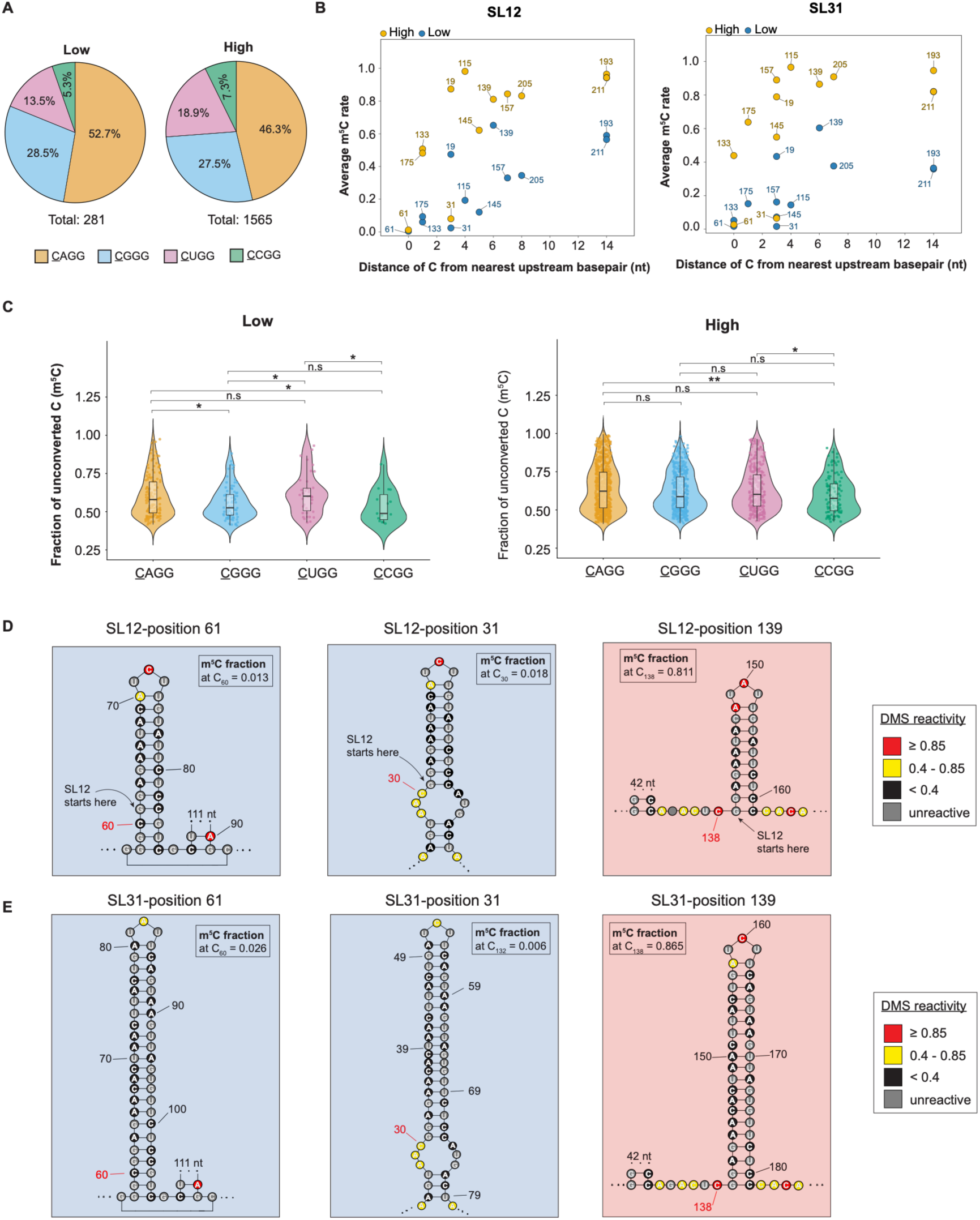
Target cytosines are positioned for NSUN2 accessibility. A) Percent composition of each nucleotide (A, C, G, U) in the CNGG context B) methylation efficiency against the distance from the target C to the proximal upstream base pair. C) Fraction of unconverted C (m^5^C) in the CAGG, CCGG, CGGG, CUGG contexts. D-E) In silico structure folding informed by DMS reactivity of SL transcripts with varied levels of methylation. Red numbers indicate C position upstream of inserted SL. With insertion of SL12, C positions 60 and 31 are unmethylated (m^5^C fraction of 0.013 and 0.018 respectively) while position 139 is highly methylated (m^5^C fraction of 0.811). With SL31, C position 60 and 31 are unmethylated (m^5^C fraction of 0.026 and 0.006 respectively and position 139 is highly methylated (m^5^C fraction of 0.865).

**Supplementary Figure 3:**
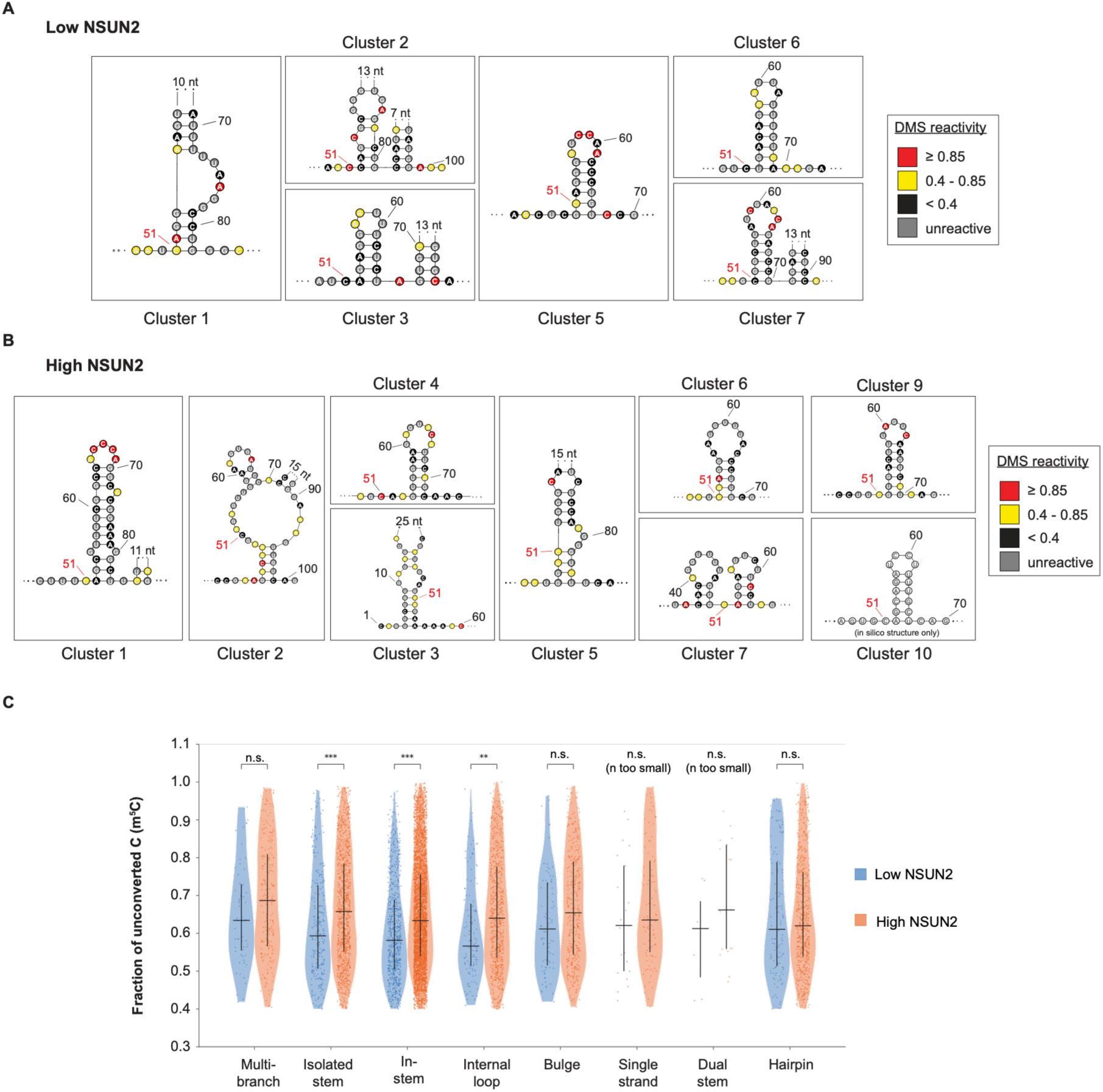
NSUN2 targets diverse RNA structures with comparable efficiency. A-B) DMS-based structures for each cluster (in Figure 4B) under low and high conditions. C) Methylation efficiency for each structural category comparing low and high NSUN2 conditions. Mann Whitney U test was performed per structure class comparing the low and high NSUN2 conditions (***p<0.001, ** p<0.01, *<0.05, and for non-significant (n.s.) values, p>=0.05).

**Supplementary Figure 4.**
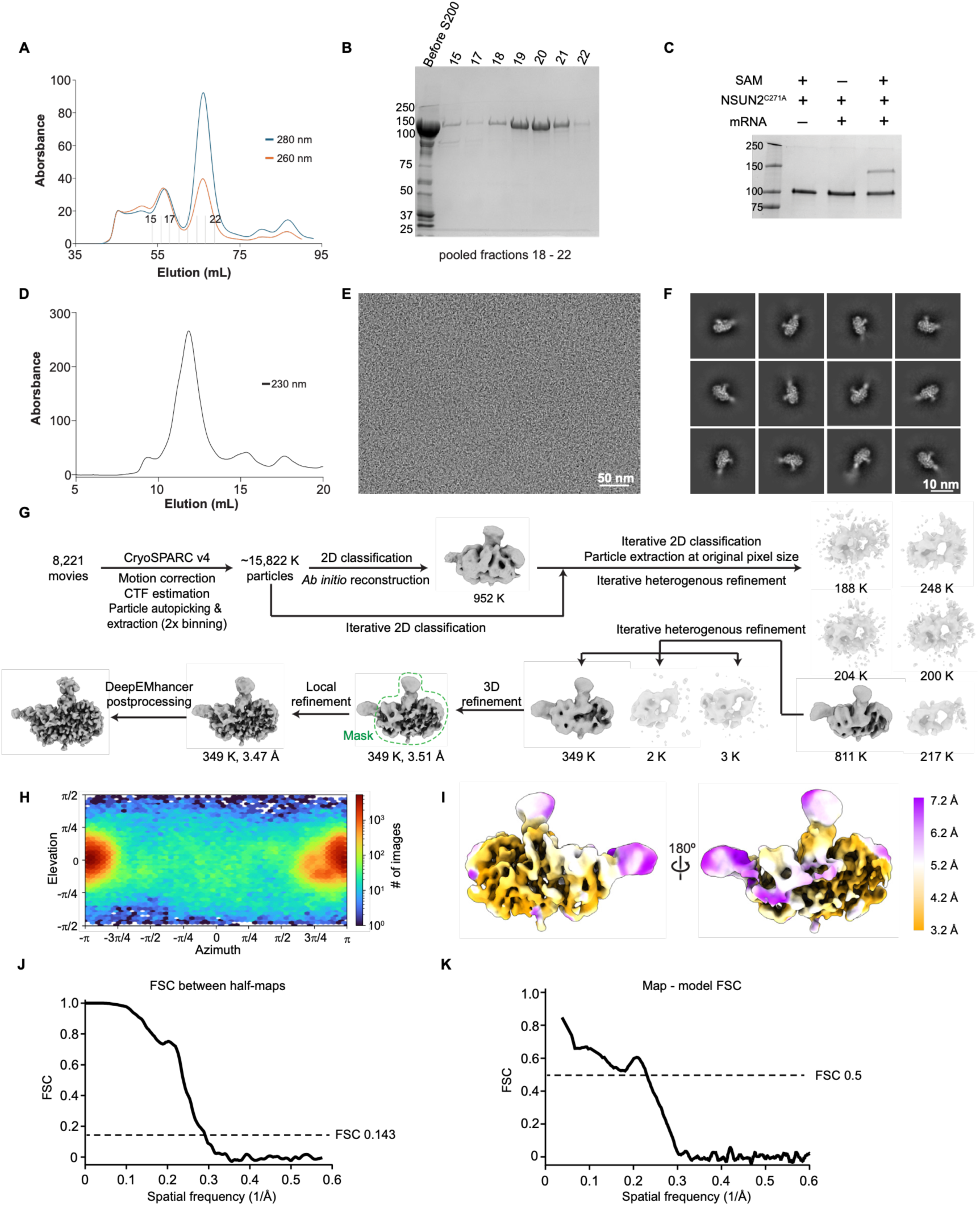
Cryo-EM data processing workflow of NSUN2-mRNA complex. A) Size-exclusion chromatogram of NSUN2-C271A B) SDS-PAGE analysis of purified NSUN2 C271A. C) SDS-PAGE analysis of NSUN2-mRNA complex. D) Size-exclusion chromatogram of the NSUN2-mRNA complex. E) Representative cryo-EM micrograph. F) Representative 2D class averages. G) Workflow of cryo-EM data processing and 3D reconstruction. H) Angular distribution of particle orientations in the final cryo-EM map. I) Local resolution estimation of the unsharpened cryo-EM map. J) Fourier shell correlation (FSC) curve of the refined map. K) FSC curve between cryo-EM map and refined model.

## Notes

### Competing Interest Statement

The authors have declared no competing interest.

