## Supplemental Table 1 for "Unveiling structurally diverse and dose-dependent human NSUN2 mRNA targets"

**Supplemental Table 1.** Cryo-EM data collection, refinement, and validation statistics.

| **Data collection** |  |
| --- | --- |
| Microscope | Glacios |
| Camera | K3 |
| Voltage (kV) | 200 |
| Magnification | x45,000 |
| Frames (no.) | 50 |
| Total electron dose (e-/Å^2^) | 51.53 |
| Calibrated pixel size (Å) | 0.868 |
| Defocus range (μm) | -1.1 to -2.3 |
| Movies | 8221 |
| **Refinement** |  |
| Accession codes |  |
| PDB (structure) | 39GK |
| EMD (map) | EMD-79460 |
| Refined particles (no.) | 349,221 |
| Symmetry imposed | C1 |
| Global resolution (Å) |  |
| FSC 0.143 (masked) | 3.47 |
| FSC 0.5 (masked) | 4.23 |
| Map postprocessing | DeepEMhancer |
| Initial model | RNA (PDB 9Z3D), protein (PDB 9Z2N) |
| Model composition |  |
| Non-hydrogen atoms | 5,102 |
| Protein residues  Nucleotide | 573  20 |
| Root mean square deviation |  |
| Bond lengths (Å) | 0.003 |
| Bond angles (°) | 0.592 |
| B factors (Å^2^) |  |
| Protein  Nucleotide | 167.94  170.60 |
| Ligands | 168.95 |
| Ramachandran plot |  |
| % favored | 95.77 |
| % allowed | 4.23 |
| % outliers | 0.00 |
| Rotamer outliers (%) | 0.97 |
| MolProbity |  |
| Clashscore | 4.40 |
| MolProbity score | 1.51 |
| Model-map comparison |  |
| FSC_model/map_ 0.5 | 4.40 |
